# Allele-resolved maps of imprinted gene regulation in the hypothalamus test the kinship theory across mammals

**DOI:** 10.64898/2026.12.18.775295

**Authors:** Elliott Ferris, Riley Spotswood, Susan Steinwand, Dimitri Traenkner, Christopher Gregg

## Abstract

Kinship theory proposes that genomic imprinting evolved from conflict between maternally and paternally inherited genes over maternal investment, and predicts that genetic monogamy and paternal care, which align the parents’ interests, relax selection on imprinted genes. This prediction is largely untested, because imprinting has been measured in few mammals and the brain regulatory elements of imprinted genes are largely unmapped. Here we built allele-resolved maps of promoter contacts (H3K27ac PLAC-seq) from the hypothalamus of reciprocal hybrid mice alongside allelic RNA-seq. The maps link 1,673 distal regions to 145 imprinted genes and identify 790 contacts at 77 of them that favour one parental allele, 84% toward the expressed allele. Contacts favoured the expressed parental allele for 108 of 145 imprinted genes (74%), and genes with significant parental contact bias were almost all imprinted (72% versus 0.5% of other genes). Such bias was largely confined to known imprinted domains, apart from one new candidate, Col22a1. Across mammals, conserved elements accelerated in lineages with genetic monogamy, paternal care or pair bonds were not concentrated at imprinted-gene contacts, even in the lineages with the strongest evidence for these traits. These regulatory elements therefore carry no detectable signature of relaxed parental conflict.

## Introduction

Genomic imprinting is the epigenetic marking of alleles according to the parent that transmitted them, which results in preferential or exclusive expression of the maternal or the paternal copy of a gene [1,2]. Allele-specific RNA sequencing of reciprocal hybrid mice has shown that the brain, and the hypothalamus in particular, is a major site of imprinted gene expression [3–7]. In addition to imprinted genes in which one parental allele is silenced (allele-silenced imprinted genes), these studies described imprinted genes in which both alleles are expressed but one parental allele is favoured (allele-biased imprinted genes, called non-canonical in earlier work) [5,8]. The extent of such biases outside known imprinted domains remains debated [9]. Imprinted genes influence growth, metabolism, feeding and social and parental behaviour, processes in which the hypothalamus has a central role [2].

Imprinted expression is established by differentially methylated imprinting control regions and is carried out through allele-specific chromatin states and three-dimensional genome organisation. At the *H19*–*Igf2* and *Dlk1*–*Dio3* domains, for example, methylation-sensitive binding of CTCF creates parent-specific domain structure that directs shared enhancers to different promoters on the two alleles [10–12]. Allele-resolved chromosome conformation maps have confirmed parent-of-origin-specific structure at imprinted loci in cultured cells and in the developing brain [13,14]. For most imprinted genes in adult brain tissue, however, the distal regulatory elements that each parental allele engages have not been mapped, and it is unknown whether the weaker biases of allele-biased imprinted genes have any correlate in chromatin contacts. Methods that enrich for contacts anchored at active regulatory elements, such as PLAC-seq and HiChIP [15,16], make it feasible to map promoter-centred contacts in tissue. Applied to F1 hybrids, they can do so separately for each allele, and reciprocal crosses allow effects of strain (*cis*-acting genetic differences) to be separated from effects of parent of origin. A basic question for interpreting such maps is how well allele-level differences in contacts correspond to allele-level differences in expression. The relationship between contact frequency and transcription is known to be quantitative and often subtle [17,18].

Genomic imprinting evolved in therian mammals, where mothers invest heavily in offspring through the placenta, lactation, and maternal behaviors and postnatal care. A leading evolutionary explanation for imprinting is the kinship theory, which proposes that imprinting evolves when a gene’s effects on relatives have different inclusive-fitness consequences for its maternally and paternally derived copies [19–21]. In mammals, a classic source of this asymmetry is multiple paternity. When a female’s offspring has different fathers, paternally derived alleles are selected to extract more maternal resources than is optimal for maternally derived alleles. The theory therefore predicts that the intensity of conflict depends on the mating system and how much each parent pays the cost of care [20,22,23]. Under lifelong monogamy the relatedness asymmetry between maternal and paternal alleles among a female’s offspring disappears, and when fathers contribute to care, the costs of offspring demand are no longer borne by the mother alone. Consistent with a link between mating system and imprinting, reciprocal hybrids between a monogamous and a promiscuous species of *Peromyscus* show parent-of-origin-dependent growth abnormalities and disrupted imprinting [24].

Whether mating systems shape imprinting more broadly remains open. The Peromyscus hybrids are the main experimental support, and a comparative test is difficult because measuring imprinting requires telling the two parental alleles apart in tissue from known crosses or families, which has been done in few mammals. A different route is to ask whether the DNA that regulates imprinted genes evolved differently in lineages that reduced parental conflict. Pair bonding, genetic monogamy and paternal care have evolved repeatedly in rodents, primates and carnivores [25–27], so each origin is an independent test. If these traits relax selection on imprinted genes, conserved regulatory elements of those genes should accumulate substitutions faster in these lineages, and the same elements should be accelerated in several of them [31,32]. We previously used this approach to find elements linked to cancer resistance and to hibernation, including elements that contact hypothalamic genes responding to fasting and refeeding [33–35]. The hypothalamus is a natural place to look: imprinted genes are expressed there [3,4], Peg3 and Mest are required for normal maternal care [66,67], and kinship theory extends parental conflict to social behaviour [23]. The obstacle is that the regulatory elements of imprinted genes in the hypothalamus, and which of them act on each parental allele, are unknown.

We tested two forms of the prediction. Under kinship theory, the relevant pressures are genetic monogamy, which equalizes relatedness among a female’s offspring, and paternal care, which shares the cost of offspring demand [20,22]. A second hypothesis concerns pair-bond behaviour itself, which depends on hypothalamic circuits [28,30]. Because lineages differ in which traits they have, we ranked them by the evidence for each before testing. An excess of accelerated elements at imprinted-gene contacts in the strongest lineages would show that mating systems reshaped the regulation of imprinted genes and point to the elements involved. Its absence, where selection should be strongest, would argue that these elements stay constrained whatever the mating system.

Here we generate allele-resolved H3K27ac PLAC-seq maps of the hypothalamus from reciprocal F1 hybrid mice. We first ask how well allelic promoter contacts correspond to allelic expression, for strain effects genome-wide and for parent-of-origin effects at imprinted genes. We then use the contact maps to define the non-coding regions that contact imprinted genes and use them to test both forms of the prediction in species where imprinting cannot be measured directly.

## Results

### Allele-resolved promoter contact maps of the hypothalamus

We performed H3K27ac PLAC-seq on hypothalamus tissue from adult female F1 hybrid offspring of reciprocal crosses between C57BL/6J (B6) and CAST/EiJ (Cast) mice (five F1bc and four F1cb libraries; **Fig. 1A, B**). F1bc mice have a B6 mother and a Cast father, and F1cb mice have a Cast mother and a B6 father, so each strain allele is maternal in one cross and paternal in the other. From the same pulverized hypothalami we also performed allele-specific RNA-seq, giving matched contact and expression data from the same mice for eight of the nine PLAC-seq samples (Fig. 1A); six further mice added RNA-seq only, for seven F1bc and seven F1cb samples in total. Libraries from both crosses had similar numbers of contacts, contact distances and *cis* read fractions, and reverse-crosslinked control libraries yielded almost no significant contacts (**Fig. S1**). Read pairs were assigned to the B6 or Cast allele using single-nucleotide polymorphisms that distinguish the strains. Allele-assigned reads from the libraries of each cross were combined, and significant contacts between 10-kb bins were called separately for each allele in each cross.

**Figure 1.**
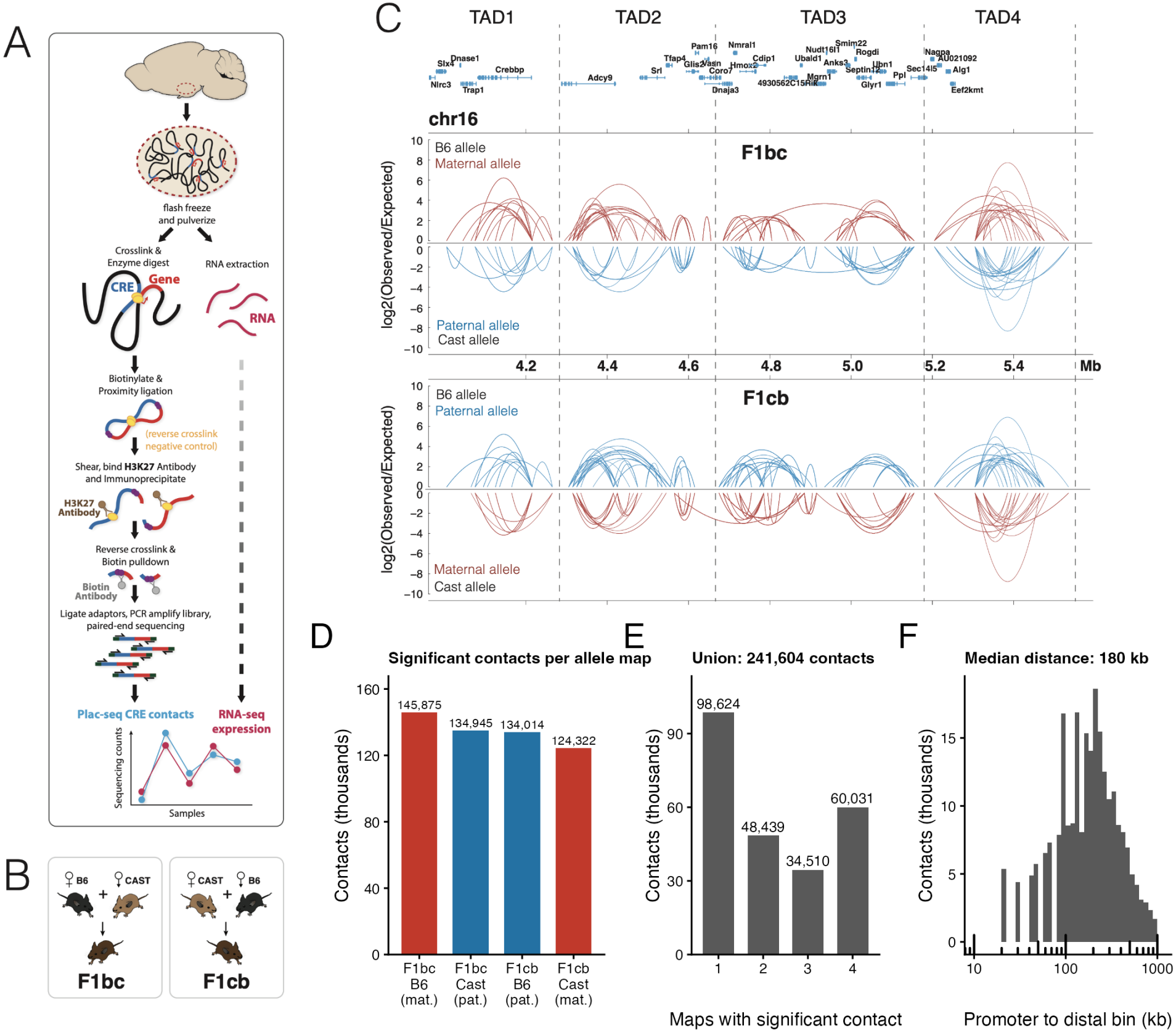
Allele-resolved H3K27ac PLAC-seq of the hypothalamus in reciprocal F1 hybrid mice. (A) Experimental workflow. Hypothalamus tissue was processed for H3K27ac PLAC-seq and for RNA-seq; eight of the nine PLAC-seq mice also contributed RNA-seq. (**B**) Reciprocal crosses. F1bc mice have a C57BL/6J (B6) mother and a CAST/EiJ (Cast) father; F1cb mice have a Cast mother and a B6 father. (**C**) Significant promoter-anchored contacts on the B6 and Cast alleles across four neighbouring topologically associating domains (TADs) on chromosome 16 in F1bc (top) and F1cb (bottom) mice. Arc height is log_2_(observed/expected) contact frequency. Arcs are coloured by parental origin (maternal, red; paternal, blue). (**D**) Number of significant contacts (at least 12 allele-specific reads, observed/expected of at least 2 and FDR < 0.1) in each of the four allele maps. (**E**) Contacts in the union of the four maps, by the number of maps in which the contact is significant. (**F**) Distance between the promoter bin and the distal bin for contacts in the union set.

Each of the four allele maps (F1bc: B6*_maternal_*, Cast*_paternal_*; F1cb: Cast*_maternal_*, B6*_paternal_*) contained between 124,322 and 145,875 significant promoter-anchored contacts (**Fig. 1D; Table S1**). Their union comprised 241,604 contacts, with a median distance of 180 kb between promoter and distal bins, linking the promoters of 34,097 annotated genes to distal regions (**Fig. 1E, F**). Within topologically associating domains, contact profiles of the two alleles were broadly similar in both crosses (**Fig. 1C**). Each map had 20,038–30,159 contacts (16–21% of its calls) that were significant in no other map, and the fraction was highest in the most deeply sequenced map (Fig. S1B). Any two maps shared about 46% of their contacts, whether they came from the same cross, the same strain or the same parent, and contacts significant in only one map usually fell just short of the threshold in the others (median FDR 0.27). Presence or absence of a significant call therefore reflects sampling near the threshold rather than allelic difference, so we quantified allelic bias from allele-specific read counts, using all bin pairs with at least five reads on an allele.

In a reciprocal design, a strain effect produces an allelic ratio with the same sign in both crosses, whereas a parent-of-origin effect produces ratios of opposite sign. At the level of individual contacts, log_2_(B6/Cast) read ratios were only weakly correlated between the two crosses (Spearman ρ = 0.17). The correlation rose from 0.11 for contacts with fewer than 20 allele-specific reads per cross to 0.51 for contacts with at least 160 (**Fig. S2A**), which shows that sampling noise dominates allelic ratios of single 10-kb contacts at this sequencing depth. We therefore summed allele-specific reads over all significant contacts of each gene (median, 7 contacts per gene; **Fig. S2F**). The resulting gene-level ratios were reproducible between crosses (ρ = 0.53 for 23,877 genes with at least 100 allele-specific reads per cross; **Fig. 2A**). For comparison, allelic expression ratios from RNA-seq of the same tissue had a between-cross correlation of 0.74 (**Fig. 2B**). Most genes fell along the diagonal that represents strain effects, and known imprinted genes fell along the anti-diagonal that represents parent-of-origin effects, for contacts as for expression (**Fig. 2A, B**). For each gene we combined the two crosses into two summary values. B6 is the maternal allele in F1bc and the paternal allele in F1cb. A gene whose contacts favour the B6 allele in both crosses therefore has a strain bias, and a gene whose contacts favour the maternal allele in both crosses (B6 in F1bc, Cast in F1cb) has a parent-of-origin bias. The contact strain index is the mean of the two crosses’ log₂(B6/Cast) contact ratios. It is positive when contacts favour the B6 allele and near zero when strain has no effect. The contact parent-of-origin index is half the difference between the two ratios, which equals log₂(maternal/paternal). For example, a gene with a ratio of +2 in F1bc and −2 in F1cb has a strain index of 0 and a parent-of-origin index of +2, a fourfold maternal bias. For genes that are not imprinted, the parent-of-origin index had a standard deviation of 0.21, which sets the noise level for a single gene. These two values let one experiment separate genetic effects of the strain from epigenetic effects of the parent.

**Figure 2.**
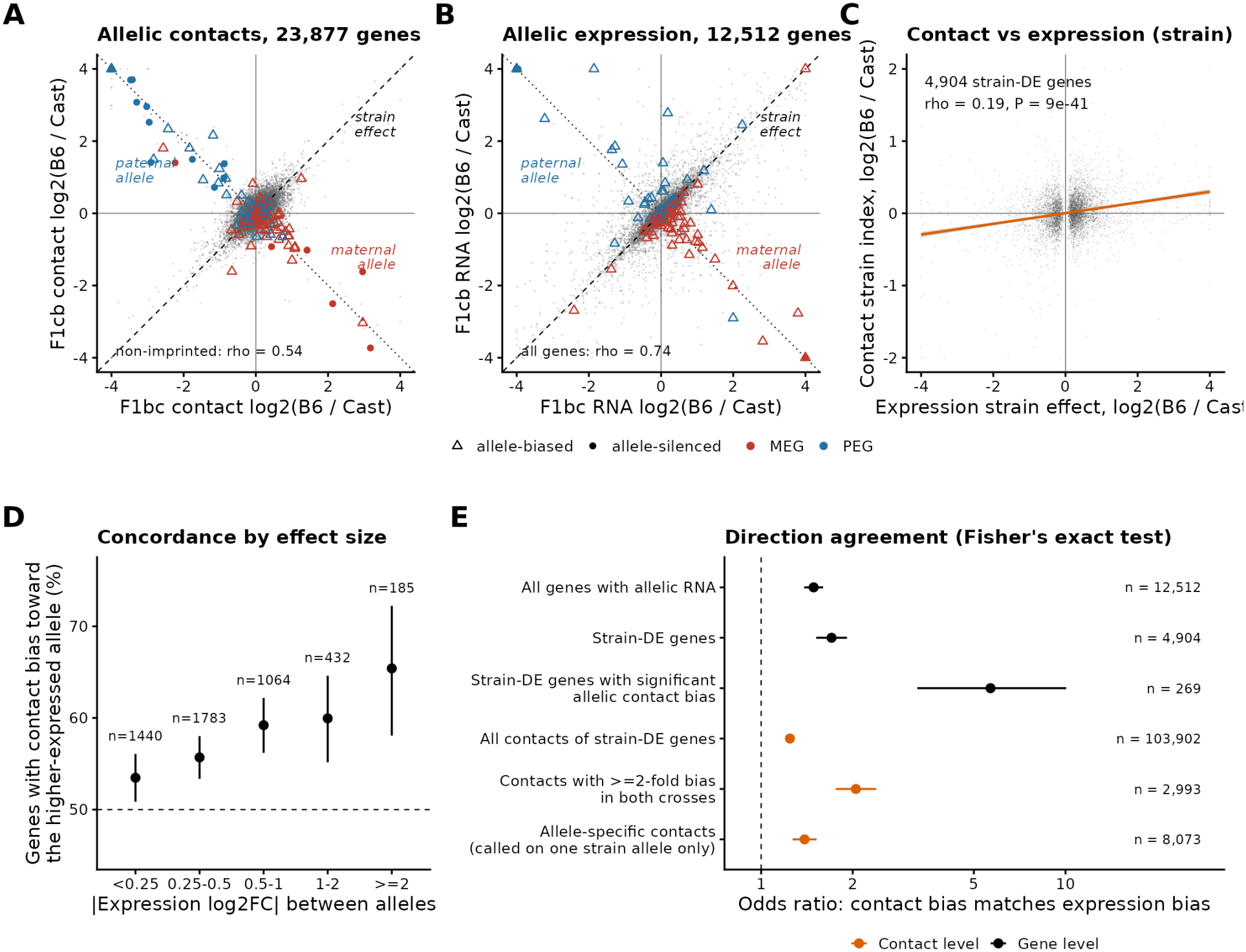
Strain-biased promoter contacts agree modestly with strain-biased expression. (**A**) Gene-level allelic contact ratios in the two reciprocal crosses. Each point is a gene with at least 100 normalised allele-specific contact reads in each cross. Values are log2(B6/Cast) of reads summed over all significant contacts of the gene. Strain effects fall along the diagonal (dashed line) and parent-of-origin effects along the anti-diagonal (dotted line). Genes imprinted in the arcuate region [8] are coloured (maternally expressed genes, MEG, red; paternally expressed genes, PEG, blue; filled circles, allele-silenced; open triangles, allele-biased). Values beyond ±4 are plotted at the axis limit. (**B**) As in A, for allelic expression from RNA-seq. (**C**) Contact strain index against expression strain effect for 4,904 genes with significant allelic expression in the same direction in both crosses (strain-DE genes). Line, linear fit with 95% confidence band. (**D**) Percentage of strain-DE genes whose contact strain index has the same sign as the expression strain effect, by size of the expression effect (points, estimates; bars, 95% binomial confidence intervals). (**E**) Odds ratios (Fisher’s exact test; bars, 95% confidence intervals) for agreement between the direction of contact bias and the direction of expression bias at the gene level (black) and the contact level (orange).

### Significant strain-biased contacts predict the direction of strain-biased expression

We first asked whether genes with a significant strain difference in their contacts also show a strain difference in expression, and the reverse. A signed-rank test across each gene’s contacts identified 955 genes whose contacts favoured one strain’s allele (FDR < 0.05; **Table S2**). Because a gene’s contacts share its promoter bin and some share distal bins, this test treats partly dependent contacts as independent and may overstate the number of genes. Of the 554 contact-biased genes with allelic expression estimates in both crosses, 269 (49%) were strain-DE, compared with 39% of other genes (odds ratio 1.47, P = 1 × 10⁻⁵; Fig. 3C). Among these 269 genes, contacts favoured the more highly expressed allele for 71% (odds ratio 5.7, 95% CI 3.3–10.1; ρ = 0.39; **Fig. 2E**). A significant strain bias in contacts therefore predicts the direction of a strain bias in expression when both are present, although half of contact-biased genes show no detectable expression difference.

**Figure 3.**
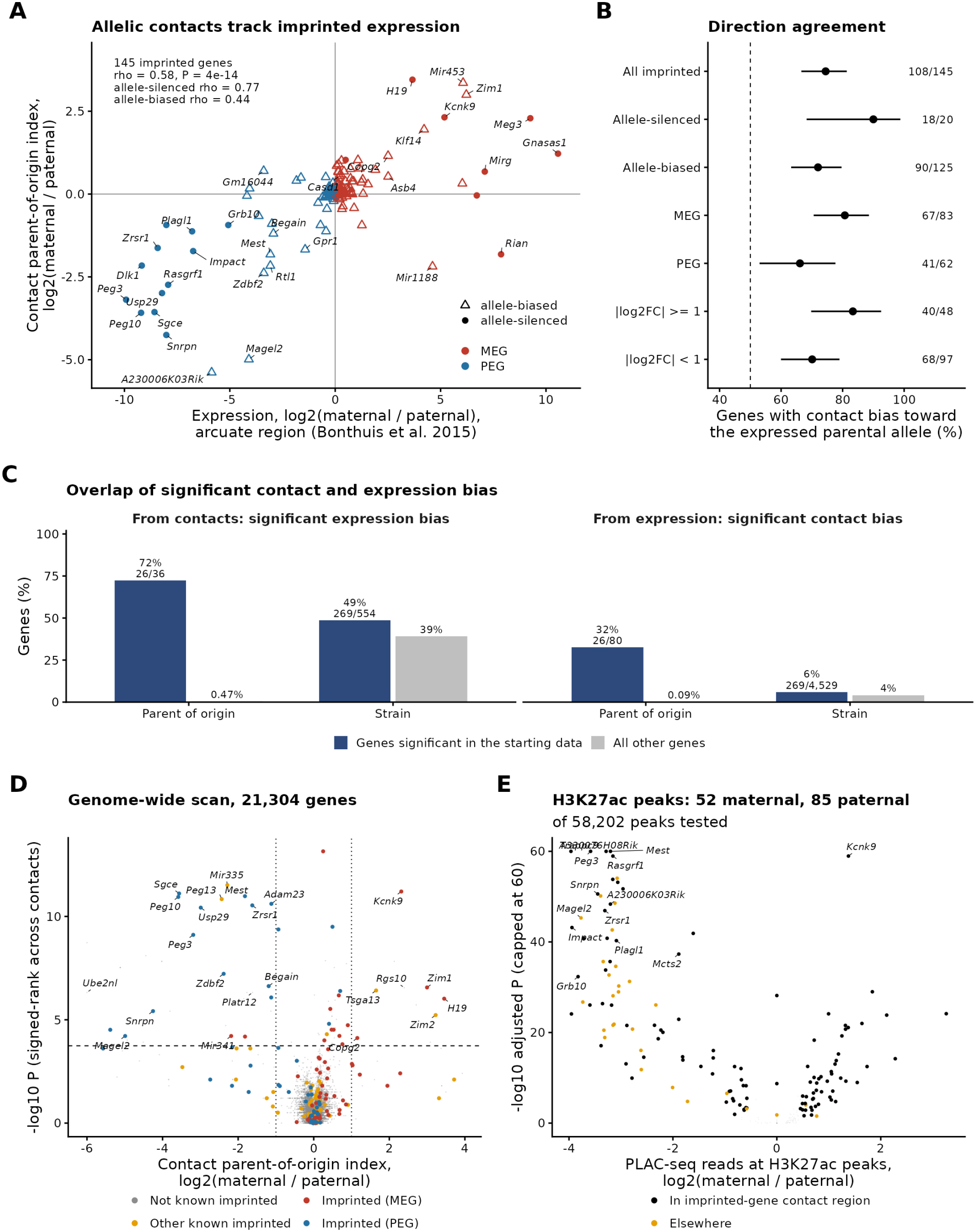
Parent-of-origin contact bias marks imprinted genes. (A) Contact parent-of-origin index against parent-of-origin expression in the arcuate region [8] for 145 imprinted genes with at least one significant contact. Colours and symbols as in Fig. 2A. Rian and Mir1188 lie in the Meg3-Rian-Mirg polycistron, which is transcribed from the Meg3 promoter; their annotated promoter bin is shared with the paternally expressed Rtl1, and their contacts reflect that bin. (B) Direction of parent-of-origin contact bias at arcuate-region imprinted genes. For each gene, the contact parent-of-origin index sums allele-resolved contact reads over all of the gene’s promoter contacts. For 108 of 145 genes (74%; binomial P = 3 × 10⁻⁹ against 50%), the index had the same sign as parent-of-origin expression: 18 of 20 allele-silenced genes (90%) and 90 of 125 allele-biased genes (72%; P = 9 × 10⁻⁷). Counting significant contacts on each allele instead of reads gave a similar result (91 of 131 genes, 69%). The median absolute index was 2.0 for allele-silenced genes (four times as many contact reads on the expressed allele) and 0.16 for allele-biased genes (about 12% more). (C) Significant parent-of-origin effects in contacts and expression coincide far more often than significant strain effects. Left: percentage of genes with significant allelic contact bias (signed-rank test across each gene’s contacts, FDR < 0.05; dark) or without it (grey) that also have significant allelic expression (parent of origin: joint model FDR < 0.05; strain: FDR < 0.05 in both crosses, same direction). Right: the reverse, the percentage of genes with or without significant allelic expression that have significant contact bias. Only genes with both a contact test and an expression estimate are counted. Fisher’s exact test: parent of origin P = 2 × 10⁻⁵⁰; strain P = 1 × 10⁻⁵. (D) Genome-wide scan for parent-of-origin contact bias. For each of 21,304 genes with at least five contacts, a Wilcoxon signed-rank test asked whether the parent-of-origin indices of its contacts differ from zero. Dashed line, FDR = 0.05; dotted lines, twofold bias. Orange points are genes reported as imprinted in the mouse by other sources (Methods). (E) Parent-of-origin imbalance of PLAC-seq reads at 58,202 H3K27ac peaks (DESeq2). Significant peaks (adjusted P < 0.05 and absolute log₂ fold change > 0.5) are coloured by whether they lie in the contact region of an imprinted gene. Labels give the nearest listed imprinted gene [8] for selected peaks (mm10 positions).

Starting from expression gave the same picture at lower strength. Of 5,699 genes with significant allelic expression in the same strain direction in both crosses (strain-DE genes), 4,904 had enough contact reads for analysis. Their contacts favoured the more highly expressed allele for 57% (odds ratio 1.70, 1.52–1.91; ρ = 0.19, P = 9 × 10⁻⁴¹; **Fig. 2C, E**). Agreement rose with the size of the expression difference, from 53% for genes with less than a 1.2-fold allelic difference to 65% for genes with at least a fourfold difference (**Fig. 2D**). This trend held within each third of contact read depth (from 51% to 72% in the lowest third and from 54% to 66% in the highest), and larger expression differences came with slightly fewer contact reads (ρ = −0.22), so it does not reflect sequencing depth. For 79 of the 269 genes with significant contact bias, contacts favoured the less expressed allele, which could reflect contacts with silencers or insulators, or opposite effects in different cell types of the tissue. Most strain differences in expression therefore have no detectable counterpart in H3K27ac-anchored contacts at 10-kb resolution, and agreement grows with the size of the expression effect.

The same pattern held for individual contacts. Contacts with at least a twofold bias in the same direction in both crosses agreed with the direction of expression for 60% of 2,993 contact-gene pairs (odds ratio 2.05), and contacts with at least 160 allele-specific reads per cross agreed with an odds ratio of 1.49 (**Fig. S2B**). Strain-specific contacts, those significant on one strain’s allele in both crosses and not significant on the other strain’s allele in either, agreed for 55% of 8,073 pairs (odds ratio 1.39). Averaged over all 103,902 contacts of strain-DE genes, agreement fell to 52.8% (odds ratio 1.24), and across all 12,512 genes with contact and expression estimates the correlation was 0.14 (P = 7 × 10⁻⁵⁷; **Table S3**). Strain-biased contacts thus carry clear information about cis-regulatory differences in expression when the contact difference is well supported, and the weak genome-wide correlation reflects the many genes and contacts with no allelic effect rather than a weak link between the two.

Strain-biased genes fell into distinct groups. Of the 4,529 strain-DE genes that also had a gene-level contact test (at least five contacts), 269 also had significant strain bias in contacts (190 in the same direction), while 387 had 30 or more contacts but no allelic difference in them (**Table S11**). Detection depended on the number of contacts: no gene with nine or fewer contacts reached significance, against 12% of those with more than 25, so most remaining genes could not be classified. SNP density between the strains did not support distal variants as the usual cause: strain-biased distal regions carried no more SNPs than other distal regions of the same genes (P = 0.19), whereas strain-biased contacts were more likely when the promoter region was SNP-rich (odds ratio 1.08 per doubling of SNPs; P = 9 × 10⁻⁹), and contact-associated genes had more SNP-rich promoter regions than contact-independent ones after adjusting for read depth and expression level (odds ratio 1.35, 1.07–1.70). For these genes, allelic differences in contacts therefore most likely reflect variation at the promoter anchor, which in an H3K27ac-anchored assay can alter all of an allele’s contacts together.

### Parent-of-origin contact bias tracks imprinted expression

We next asked whether parent-of-origin contact bias tracks imprinted expression, starting with genes whose imprinting we could confirm in the same tissue. The reference set was the 157 genes with imprinted expression at a 1% false discovery rate in the arcuate nucleus region (ARN) of the hypothalamus [8], a dissection centred on the arcuate nucleus that includes adjacent tissue. Our allele-specific RNA-seq of the same hypothalami gave parent-of-origin expression estimates for 130 of these genes, and these agreed with the arcuate region estimates (ρ = 0.87; **Fig. S2D**). Sixty-four of the 130 had significant parent-of-origin expression in whole hypothalamus (FDR < 0.05), and 62 of the 64 were biased toward the parental allele reported for the arcuate region. They comprised 13 allele-silenced genes, with at least 99% of expression from one parental allele in at least one tissue (canonical in [8]), and 51 allele-biased genes, expressed from both alleles with one favoured (non-canonical in [8]). For these 64 genes, the contact parent-of-origin index pointed toward the expressed parental allele for 55 (86%; one-sided binomial P = 2 × 10⁻⁹) and was correlated with parent-of-origin expression (ρ = 0.77, P = 1 × 10⁻¹³). Agreement held for all 13 allele-silenced genes and for 42 of the 51 allele-biased genes (82%; ρ = 0.61). When imprinting is confirmed in the tissue, the parental allele that carries more promoter contacts is almost always the expressed allele.

The arcuate region reference set extends this test to allele-biased genes whose small biases are often below detection in whole hypothalamus. Of its 157 genes (24 allele-silenced and 133 allele-biased), 145 had at least one significant contact. Imprinted genes had more contacts than other genes (median 17 versus 7; Wilcoxon P = 7 × 10⁻¹⁸), which makes their contact indices more precise. The contact parent-of-origin index was correlated with arcuate region parent-of-origin expression within each class, with ρ = 0.77 for the 20 allele-silenced genes (P = 7 × 10⁻⁵) and ρ = 0.44 for the 125 allele-biased genes (P = 2 × 10⁻⁷; **Fig. 3A, B**; **Table S4**). No such relationship existed for the 12,400 genes that are not imprinted (ρ = −0.003), as expected if their indices reflect noise. Parent-of-origin contact bias therefore follows imprinted expression across the range of imprinting strength, from a silenced allele to a modest allelic bias.

Parent-of-origin effects appeared in contacts far more faithfully than strain effects of the same size. Among genes with at least a fourfold allelic expression difference in our RNA-seq, contacts favoured the expressed allele for 20 of 22 imprinted genes (91%; ρ = 0.83) but for 121 of 185 strain-DE genes (65%; ρ = 0.33), and at least a twofold difference gave 25 of 29 (86%) versus 380 of 617 (62%). This fits the way imprinting acts: allele-specific methylation and CTCF binding reorganise contacts across whole domains, whereas most strain variants are expected to change expression within contacts present on both alleles. Our RNA-seq also identified 23 genes outside the arcuate region set with significant parent-of-origin expression, 6 of them on a curated list of mouse imprinted genes. Their contact indices leaned toward the expressed allele as a group (17 of 23; one-sided signed-rank P = 0.002; Table S10a), with most of the signal from genes within 0.5 Mb of known imprinted genes. The clearest was B3gnt2, 0.10 Mb from the Commd1-Zrsr1 domain, whose 1.5-fold maternal expression bias was matched by a significant maternal contact bias (FDR = 0.001). Allele-resolved contacts therefore separate imprinting from genetic cis effects and can help nominate imprinted genes near known domains.

We then tested for parent-of-origin effects in each data type separately and compared the significant genes. A signed-rank test across each gene’s contacts identified 83 genes with significant parent-of-origin contact bias (FDR < 0.05; **Table S5**). Thirty-six of these had parent-of-origin expression estimates in our RNA-seq; most of the others were microRNAs and other non-coding RNAs in imprinted domains, which the RNA-seq did not measure. Twenty-six of the 36 (72%) had significant parent-of-origin expression, compared with 0.5% of other genes (odds ratio 555, P = 2 × 10⁻⁵⁰; Fig. 3C), and in 25 of the 26 the contacts and expression favoured the same parental allele. The exception, Inpp5f, expresses paternal isoforms from internal promoters marked by maternal methylation, while its full-length transcript is biallelic [64,65]; its contacts, summarized across all of the gene’s promoter bins, favoured the maternal allele. For strain effects the corresponding figures were 49% against 39% and 71% agreement (above). The result did not depend on the cutoff: at contact FDR < 10%, 28 of 42 genes (67%) had significant parent-of-origin expression (odds ratio 443, P = 7 × 10⁻⁵³), and 27 of the 28 agreed in direction. A significant parental bias in contacts therefore almost always marks a gene with imprinted expression in the same direction. Conversely, of 80 genes with significant parent-of-origin expression and enough contacts to test, 67 (84%; binomial P = 3 × 10⁻¹⁰) had contacts that leaned toward the expressed allele, including 42 of the 54 whose contact bias did not reach significance on its own. Twenty-six (32%) reached significant contact bias, compared with 0.1% of other genes (**Fig. 3C**). Detection depended on the size of the expression bias: 17 of 30 genes (57%) with at least a twofold bias reached significance, against 9 of 50 (18%) with smaller biases. Several strongly imprinted genes were missed because they had few contacts (Impact, Nap1l5, Rasgrf1 and Klf14, with 6–8 each), and Dlk1 fell just short (FDR = 0.054). Contact bias therefore follows imprinted expression in direction for most imprinted genes, and the significance test detects it reliably when imprinting is strong or a gene has many contacts.

Together, these maps define the hypothalamic regulatory inputs to imprinted genes. The 146 arcuate-region imprinted gene entries made 3,694 significant promoter contacts with 1,673 distal 10-kb regions (median 17 contacts per gene; median distance 210 kb; 83% more than 100 kb away). Of the 3,294 contacts with at least 10 allele-specific reads in each cross, 790 at 77 genes were biased at least twofold toward the same parental allele in both crosses (300 maternal and 490 paternal; 24% of contacts, against 0.68% at genes that are not imprinted), and 663 of the 790 (84%) favoured the expressed allele (**Fig. 4; Tables S4-S6**). Most imprinted genes therefore engage distal regions with a measurable preference for one parental allele, and that preference usually matches the expressed allele.

**Figure 4.**
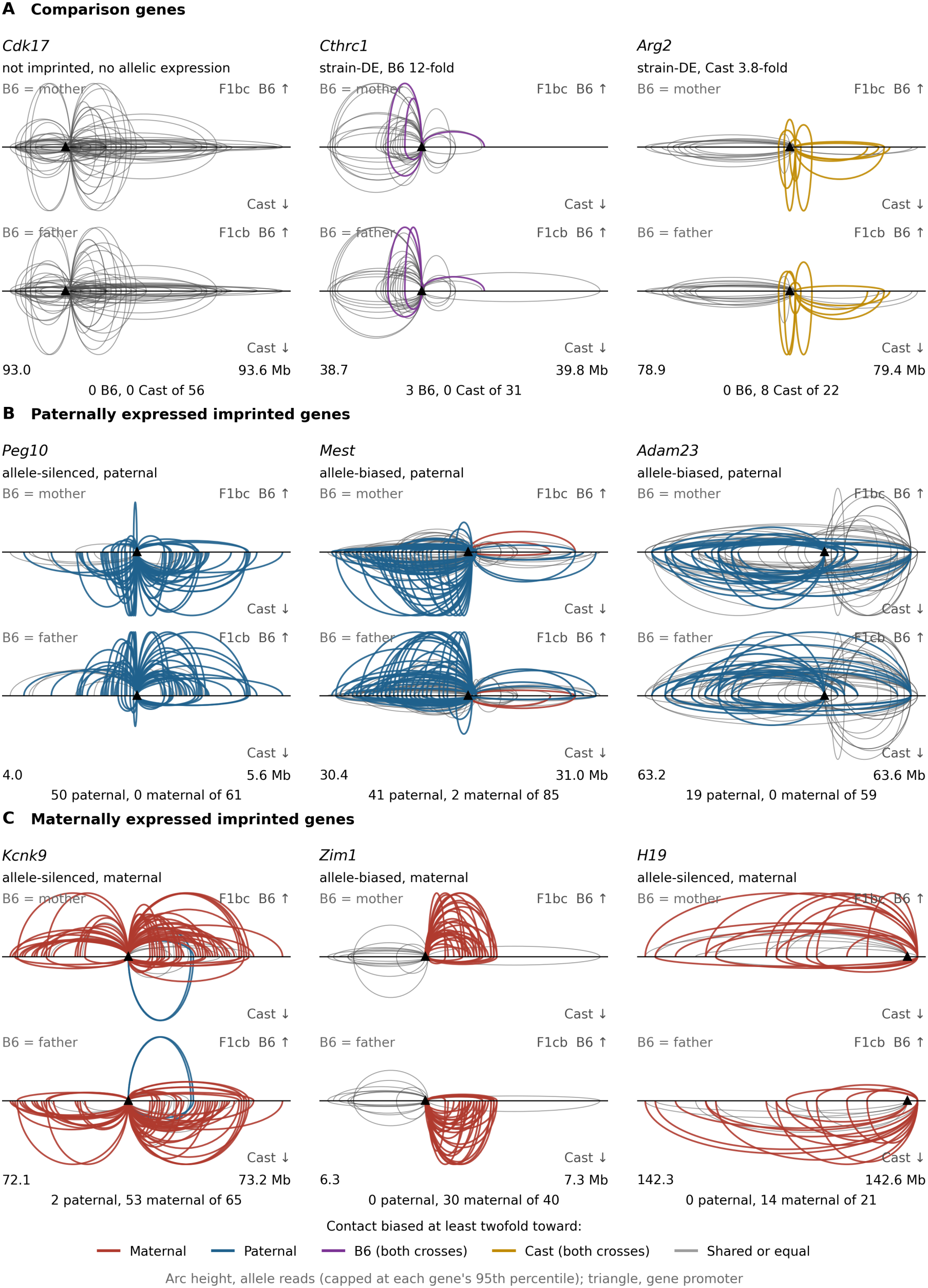
Allelic promoter contacts of imprinted genes compared with strain-biased genes. Each gene is shown in F1bc mice (upper panel; B6 allele from the mother) and F1cb mice (lower panel; B6 allele from the father). Arcs join the gene’s promoter bin (triangle) to the distal bins of its significant promoter-anchored contacts. Arc height is proportional to the contact’s allele-specific reads on the B6 allele (above the axis) or the Cast allele (below the axis), capped at the 95th percentile of the gene’s allele read counts. A contact is coloured maternal (red) or paternal (blue) when reads from that parent’s allele are at least twice those from the other allele in both crosses, and B6 (purple) or Cast (ochre) when reads from the same strain’s allele are at least twice those from the other allele in both crosses. Each call requires at least 10 allele-specific reads in each cross, and all other contacts are grey. Across genes that are not imprinted, these rules call 0.3% of contacts maternal, 0.3% paternal and 1.6% strain-biased. Numbers below each gene count its biased contacts. (A) Comparison genes: Cdk17, with no allelic expression; Cthrc1, with 12-fold higher expression from the B6 allele; and Arg2, with 3.8-fold higher expression from the Cast allele. The strain examples are the genes with the strongest contact strain bias in the direction of expression among non-imprinted strain-DE genes with at least a twofold expression difference and at least 20 contacts, excluding ribosomal protein, Ifit and predicted (Gm) genes. (B) Paternally expressed and (C) maternally expressed imprinted genes. Within each class (allele-silenced, allele-biased) and direction of expression, genes are the top-ranked by parent-of-origin contact bias (signed-rank test) among genes whose parent-of-origin expression was confirmed in our hypothalamus RNA-seq, with one gene per imprinted domain. H19 is from the arcuate region set, because Kcnk9 was the only confirmed allele-silenced maternally expressed gene with enough contacts. Class and direction of expression follow the arcuate region data [8].

### Parent-of-origin contact bias is largely confined to known imprinted domains

Because the 83 genes with significant parent-of-origin contact bias came from a scan of all 21,304 genes with at least five contacts, they also show where such bias occurs in the genome (**Fig. 3D; Table S5**). For genes not known to be imprinted, 4.7% had P < 0.05, close to the 5% expected by chance, so the test did not produce excess false positives (**Fig. S2C**). Grouping genes within 2 Mb of each other, the 83 genes fell into 18 loci. Fifteen are established imprinted domains (Zdbf2-Adam23, Plagl1, Grb10, Zrsr1-Commd1, Dlk1-Dio3, Kcnk9-Peg13, Nnat, Gnas, Peg10-Sgce, Mest-Copg2, Peg3-Zim1, Snrpn-Magel2, Inpp5f, H19 and Rasgrf1), and these held 79 of the 83 genes, including all 49 with at least a twofold bias. Most genes in these domains that are not themselves known to be imprinted are non-coding RNAs, such as the Mir344 cluster in the Snrpn-Magel2 region, or neighbours that share contact bins with an imprinted gene. Rgs10, for example, lies 260 kb from Inpp5f, and both genes had maternally biased contacts. The remaining three loci each held one weakly biased gene (at most 1.5-fold): Ptprm, a non-coding gene on chromosome 1, and a non-coding gene near Bcat1, which is listed as imprinted [8] but showed no parental bias here. This is close to the number of false positives expected at FDR < 0.05 (about 4 of 83 genes). Combining the contact and expression evidence for each gene (signed Stouffer method; 11,612 genes with both measurements) did not reveal new candidates either. Four genes reached significance only when the two were combined (*Ube3a, Bag3, Src* and *Olfr1344*); all four are on imprinted-gene lists and were maternally biased in both data types. Every unlisted gene that was significant in the combined test was already significant in the RNA-seq alone or lay within a known imprinted domain (**Table S10b**). Parent-of-origin contact bias outside known imprinted domains is therefore rare and weak in these data, and the strong biases identify known imprinted domains.

A second test, independent of the gene-level scan, gave the same answer. We tested parent-of-origin imbalance of PLAC-seq reads directly at 58,202 H3K27ac peaks, using a model that separates the effect of strain from the effect of parent (**Fig. 3E; Table S6**). This identified 137 peaks, 52 with a maternal bias and 85 with a paternal bias. Of these, 133 (97%) lay in known imprinted domains: 109 within the contact regions of arcuate-region imprinted genes (compared with 1.5% of all other peaks; odds ratio 253, P = 2 × 10⁻¹⁶⁷), 21 in the *Snrpn-Magel2* region, two at *Rasgrf1* and one near *Peg3*. One of the four remaining peaks contacts only *Col22a1*, which is not on any imprinted-gene list but had significant maternal expression in our RNA-seq (1.75-fold); the peak was also maternally biased. Col22a1 is therefore a candidate new allele-biased imprinted gene supported by two independent data types. Calls based only on whether a contact was significant on each allele were not informative: they gave similar numbers of maternal-only and paternal-only contacts (6,561 and 6,597), and 97% involved genes that are not imprinted, as expected if most such calls reflect sampling noise. At the depth and resolution of these data, parent-of-origin-specific regulatory architecture in the hypothalamus is therefore largely restricted to known imprinted domains, and the contact maps define the non-coding regions that each parental allele of these genes engages (**Tables S4-S6**).

### Elements that evolved rapidly in pair-bonding and biparental lineages are not enriched at imprinted gene contacts

We next asked whether the non-coding regions that contact imprinted genes carry signs of accelerated evolution in mammals with pair bonding or biparental care. We identified conserved non-coding regions (CRs) in species that lack the trait and tested each for an accelerated substitution rate on each foreground branch (**Fig. 5A; Table S7**), an approach we previously used to identify elements associated with cancer resistance and with hibernation [33–35]. The pair-bonding analysis used five lineages with the trait (prairie vole, American beaver, owl monkey, titi monkey and gibbon) and the biparental-care analysis used four (prairie vole, beaver, marmoset and wolf) [26,68–76]. Each analysis was repeated with the same number of related lineages from the same orders that lack the trait, such as brown rat for prairie vole and domestic cat for wolf (**Table S7**). Between 1.3% and 10.2% of roughly one million CRs were accelerated on a given branch. Rates were highest on the vole and beaver branches (9.1–10.2%) and lower on their rodent controls (5.2–7.3%; Fig. 5B). CRs accelerated in two or more lineages (pARs) numbered 20,694 for pair bonding and 30,311 for biparental care, compared with 14,558 and 14,785 for the control sets; 17,994, 26,319, 12,748 and 12,971 remained after removing regions on sex chromosomes or overlapping coding sequence (**Table 1**). The larger trait counts reflect the higher acceleration rates on the vole and beaver branches, not a greater tendency to converge: relative to the number expected if lineages accelerated independently, pARs were in similar excess in trait and control sets (observed/expected 1.24 versus 1.22 for pair bonding, and 1.16 versus 1.17 for biparental care; **Fig. 5C**). Because vole and beaver contribute most accelerated regions and belong to both trait sets, the two analyses are not independent. These matched trait and control sets nonetheless allow a direct test of whether convergent acceleration is concentrated near imprinted genes.

**Figure 5.**
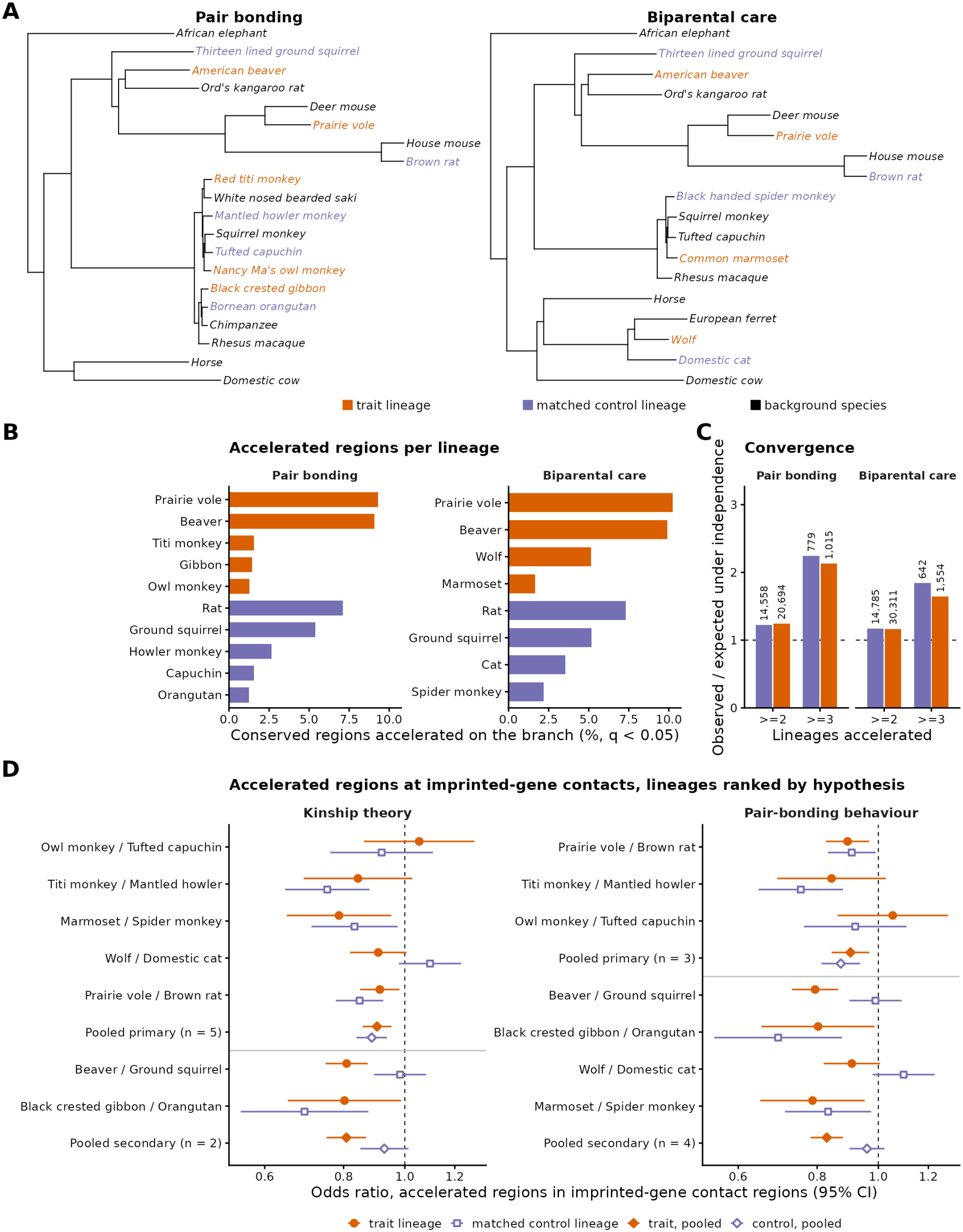
Convergently accelerated regions in pair-bonding and biparental mammals are not enriched in non-coding regions that contact imprinted genes. (**A**) Phylogenies of the species used in the pair-bonding (left) and biparental-care (right) analyses, pruned from the tree of the 447-mammal alignment, with branch lengths from the neutral model. Foreground lineages with the trait are orange, phylogenetically matched foreground lineages without the trait are purple, and background species used to define conserved regions are black. (**B**) Percentage of tested conserved regions that are accelerated (phyloP, q < 0.05) on each foreground branch. (**C**) Number of conserved regions accelerated in at least two or at least three lineages, relative to the number expected if lineages were independent given the rate on each branch. Observed counts are shown above the bars. (D) Accelerated regions at imprinted-gene contacts in lineages ranked by hypothesis (Table S7b). For each trait lineage (filled circles) and its matched control lineage from the same order (open squares), odds ratios (Fisher’s exact test; bars, 95% confidence intervals) compare accelerated regions (q < 0.05) with other autosomal non-coding conserved regions of the same analysis for overlap with the promoter and distal bins of contacts of arcuate-region imprinted genes. Diamonds are Mantel-Haenszel pooled odds ratios for the primary and secondary lineages of each hypothesis; grey lines separate the tiers. Left, kinship theory (genetic monogamy or direct male care); right, pair-bonding behaviour. Trait lineages, orange; matched controls, purple. The pooled pAR analysis by imprinted-gene subset is in Fig. S3D.

**Table 1.** pARs in non-coding regions that contact imprinted genes. Regions are the promoter and distal 10-kb bins of hypothalamus PLAC-seq contacts of the 145 genes imprinted in the arcuate region that have contacts (146 Ensembl gene entries; 564 intervals, 17.95 Mb). CRs, conserved non-coding regions on autosomes; pARs, CRs accelerated in two or more foreground lineages. Odds ratios compare pARs with all other CRs (Fisher’s exact test). The adjusted odds ratio is from logistic regression with CR width and GC content as covariates. The Woolf test compares each trait set with its matched control set. The last column is the empirical probability that matched random gene sets give an odds ratio at least as high.

| **Lineage set** | **CRs** | **pARs** | **pARs in imprinted-gene regions** | **Other CRs in regions** | **Odds ratio (95% CI)** | ***P*** | **Adjusted odds ratio** | **Woolf *P* vs control** | **Random gene sets *P*** |
|---|---|---|---|---|---|---|---|---|---|
| Pair bonding | 817,568 | 17,994 | 127 (0.71%) | 0.92% | 0.77 (0.64–0.92) | 0.0029 | 0.80 | 0.88 | 0.88 |
| Control lineages (no pair bonding) | 851,161 | 12,748 | 92 (0.72%) | 0.92% | 0.79 (0.63–0.96) | 0.021 | 0.81 | – | 0.74 |
| Biparental care | 895,240 | 26,319 | 202 (0.77%) | 0.91% | 0.84 (0.73–0.97) | 0.015 | 0.85 | 0.85 | 0.84 |
| Control lineages (no biparental care) | 896,522 | 12,971 | 102 (0.79%) | 0.91% | 0.86 (0.70–1.05) | 0.15 | 0.89 | – | 0.41 |

We first asked whether pARs, pooled across all lineages of each analysis, are concentrated in the non-coding regions that contact imprinted genes. The promoter and distal bins of contacts of arcuate-region imprinted genes cover 17.95 Mb in 564 intervals. After removing CRs that overlap coding sequence, these regions held 0.71% of pair-bonding pARs against 0.92% of other CRs (odds ratio 0.77, 95% CI 0.64–0.92), and 0.77% of biparental-care pARs against 0.91% (0.84, 0.73–0.97; **Table 1**). Distal bins alone, which exclude promoters, gave the same result (0.77 and 0.84). Matched control lineage sets showed the same slight depletion (0.79 and 0.86; Woolf P = 0.88 and 0.85), and adjusting for CR width and GC content did not change the estimates (**Table 1; Fig. S3A**). The depletion was not specific to imprinted genes. Among all CRs, those inside any gene’s contact region were less often accelerated (odds ratios 0.84 and 0.96), as expected if conserved elements in active regulatory regions are under stronger constraint, and imprinted genes fell within the range of 2,000 matched random gene sets (empirical P = 0.88 and 0.84; **Fig. S3B, C**). No subset of imprinted genes differed: allele-silenced and allele-biased genes, MEGs and PEGs, genes with parent-of-origin contact bias and H3K27ac peaks with parent-of-origin imbalance all gave odds ratios at or below one or intervals that included one (all Woolf FDR ≥ 0.99; **Fig. S3D; Table S8**). Contact regions of a broader curated list of mouse imprinted genes held slightly more biparental-care pARs than other gene contact regions (odds ratio 1.15, 1.01–1.30), but the matched controls gave a similar value (1.06, 0.87–1.28), so this excess is not specific to the trait. No individual arcuate-region imprinted gene had more pARs than expected from its number of CRs (lowest FDR 0.48; **Table S9**). Pooled across all lineages, convergent acceleration in these traits shows no preference for imprinted-gene contacts.

The lineages fit the two hypotheses that link imprinting to family structure unequally, so we tested the hypotheses separately (**Table S7b**). Kinship theory predicts weaker conflict over maternal resources when a female’s offspring share one father and when fathers care for young. Its primary set therefore held lineages with genetic evidence of low extra-pair paternity or strong direct male care (owl monkey, titi monkey, marmoset, wolf and prairie vole); the beaver, with frequent multiple paternity, and the black crested gibbon, which often breeds in two-female groups and gives little direct male care, were secondary. The pair-bonding hypothesis concerns hypothalamic circuits for selective attachment; its primary set held lineages with experimental or field evidence of partner preference or lasting pair bonds (prairie vole, titi monkey and owl monkey). Each lineage was compared with a matched control lineage from the same order. Because few regions are accelerated on primate branches, we tested each lineage separately and pooled lineages within each set, in addition to testing regions accelerated in two or more lineages. Ranking lineages in advance means that any signal could be traced to a specific behaviour, and that a null result applies to the lineages in which selection should be strongest.

Neither hypothesis was supported (**Fig. 5D; Tables S7c-S7g**). In the kinship primary set, accelerated regions were slightly under-represented in imprinted-gene contact regions (pooled odds ratio 0.90, 95% CI 0.86–0.95), to the same degree as in matched controls (0.89, 0.84–0.94; trait/control ratio 1.02, 0.95–1.10, P = 0.62). The pair-bonding primary set gave the same result (0.90, 0.84–0.97, against 0.87, 0.81–0.94; ratio 1.04, 0.94–1.14, P = 0.48). Only the owl monkey, the lineage with the strongest evidence for genetic monogamy and male care, had an odds ratio above one, and it was not significant (1.05, 0.86–1.29). The results were similar for maternally and paternally expressed genes, held when any single lineage was left out, and fell within the range of 2,000 random gene sets matched for the number of conserved regions in their contact regions (P = 0.76 and 0.20). Regions accelerated in two or more primary lineages were not enriched either (pair bonding, odds ratio 0.74, 0.47–1.16; kinship, 1.05, 0.78–1.40). The secondary lineages of both hypotheses were slightly more depleted than their controls (kinship, ratio 0.87, P = 0.017; pair bonding, 0.86, P = 0.0009), driven mainly by the beaver and, for pair bonding, the wolf. Applied to the same hypothalamus contact map, this approach detected convergently accelerated elements concentrated at contacts of genes that respond to fasting and refeeding in hibernating mammals [34], so the absence of a signal here is unlikely to reflect a lack of sensitivity. These data exclude a trait-specific excess of accelerated regions at imprinted-gene contacts larger than about 10–14% in the lineages where kinship or pair-bonding selection should be strongest.

## Discussion

We built a genome-wide, allele-resolved map of the regulatory regions that contact imprinted genes in the adult hypothalamus. It links 1,673 distal regions, most of them more than 100 kb away, to 146 imprinted gene entries, and identifies 790 contacts at 77 of these genes that are biased toward the maternal or the paternal allele, 84% of them toward the expressed allele. Earlier allele-resolved studies in the brain examined selected imprinted domains [14,77]; this map covers every promoter, is paired with allelic expression from the same tissue, and separates parent-of-origin from strain effects. These allele-specific inputs are a strong and specific marker of imprinting: a significant parental bias in contacts almost always marked a gene with imprinted expression in the same direction, whereas strain-biased contacts accompanied only a subset of strain effects on expression. Strain-biased genes separated into those with allelic differences in their contacts (190 genes) and those whose alleles share contacts (387 genes), distinguishing variants that alter promoter contacts from effects that leave contacts unchanged. Parental contact bias was largely confined to known imprinted domains, with one new candidate imprinted gene, *Col22a1*, supported by both expression and an allele-biased regulatory element. Using the map, we found no excess of convergent acceleration at imprinted-gene contacts in mammals with pair bonding or biparental care, including the lineages with the strongest evidence for genetic monogamy and paternal care. To our knowledge, this is the first genome-wide catalogue of the maternal and paternal regulatory inputs to imprinted genes in the hypothalamus, and a resource for testing how these inputs shape imprinted expression and behaviour and diverged across species.

Strain effects on expression divided into distinct groups. For 269 genes, a significant strain bias in expression was accompanied by a significant strain bias in contacts, and for 190 of them (71%) the two favoured the same allele. These genes are candidates for cis-regulatory variants, mostly near the promoter, that change how strongly a promoter engages its distal regions, and their biased contacts identify the regions to test (Table S11). Strain-biased contacts tracked SNP density at the promoter rather than in the distal regions, consistent with variants that alter acetylation at the promoter anchor and so change all of an allele’s contacts together. The 79 genes with opposite biases may reflect repressive contacts, differences in acetylation rather than looping, or noise. A second group of 387 strain-biased genes had 30 or more contacts but no allelic difference in them, so their expression differences most likely arise within contacts present on both alleles, for example through variants in promoters or transcription factor binding sites, or after transcription [17,18]. Most remaining strain-biased genes had too few contacts to classify: none with nine or fewer contacts reached significance, against 12% of those with more than 25. Measurement also limits agreement: allelic ratios of single 10-kb contacts are noisy at typical depths, the PLAC-seq signal combines contact frequency with H3K27ac occupancy, and bulk tissue averages over cell types. Allele-resolved contact maps from tissue are therefore best used to separate strain effects that act through changes in promoter contacts from those that do not, and to nominate the distal regions to test in the first group.

Imprinted genes were a clear exception. Of genes with significant parent-of-origin contact bias and an expression estimate, 72% had significant imprinted expression, against 0.5% of other genes, and all but one favoured the same parental allele; most other imprinted genes leaned toward the expressed allele even when their contact bias did not reach significance. This is expected where differential methylation, allele-specific CTCF binding and loss of active chromatin on the silent allele alter contacts across whole domains [10,12], and where an H3K27ac-centred assay loses signal from a silent promoter. The contact test detected strong imprinting reliably and weak imprinting only at genes with many contacts, so it complements expression measurements rather than replacing them. Parent-of-origin contact bias was largely confined to known imprinted domains, and combining contact and expression evidence recovered known imprinted genes such as Ube3a but no new loci. This is consistent with the view that parental effects on gene regulation are concentrated in and around classical imprinted regions [9], while leaving open that weaker effects elsewhere fall below our power to detect; the one new candidate, *Col22a1*, needs independent validation. Within known domains, the maps catalogue the distal regions engaged by each parental allele of imprinted genes in the adult hypothalamus (**Tables S4-S6**), which can guide functional tests of individual elements.

Kinship theory predicts that genetic monogamy and paternal care relax selection on imprinted genes, but apart from the Peromyscus hybrids [24] this had not been tested across species. Our maps made a test from genome sequence possible, and it found no support. Pooled across all lineages, pARs were slightly less frequent in regions that contact imprinted genes than in other regions (upper confidence bounds 0.92 and 0.97), as they were in matched control lineages and random gene sets. Ranking lineages by the evidence for genetic monogamy and paternal care, the traits that kinship theory ties to parental conflict, or by the evidence for pair-bond behaviour did not change this: in the strongest lineages, accelerated regions at imprinted-gene contacts exceeded those of matched controls by no more than 10–14%. The same approach and contact map detected convergent acceleration at fasting-refeeding genes in hibernating mammals [34], so the method can find such signals when they exist. The mild depletion appears to be a general property of active contact regions, where conserved elements may be under stronger constraint. Conserved regulatory elements of imprinted genes in the hypothalamus therefore appear to remain under constraint whatever the mating system; if mating systems have shaped imprinting, they have done so through mechanisms or tissues this test does not capture.

There are several ways to interpret the negative result. The premise may be wrong. Imprinted genes have dosage-sensitive functions in growth, metabolism and brain development that would maintain purifying selection on their regulatory elements whether or not parental conflict persists, and the kinship theory identifies sources of asymmetry other than multiple paternity, including sex-biased dispersal and social interactions among relatives, that could maintain conflict in monogamous species [22,23]. Alternatively, relaxation may have occurred in ways that our test cannot see. Acceleration tests detect increased substitution rates in elements conserved across the background species, whereas imprinting control regions are often CpG-rich, lineage-specific and poorly alignable, and loss or gain of imprinting can occur through changes in methylation or in a few binding sites. The lineages with the clearest genetic monogamy and paternal care are primates, whose branches carry few accelerated regions; the owl monkey, with the strongest evidence, was the only lineage with a point estimate above one. The contact map comes from adult mouse hypothalamus, whereas parental conflict over maternal investment is expected to be strongest in the placenta and in early life, and the regulatory regions of the foreground species may differ from those of the mouse. Finally, these traits may be young relative to the time needed for relaxed constraint to produce a detectable excess of substitutions in short elements. Telling these explanations apart will require measuring imprinting directly in more species with and without genetic monogamy and paternal care.

Our study has further limitations. Contacts were called on reads pooled within each cross and allele, so contact-level statistics could not use biological replicates; we relied on consistency between reciprocal crosses and on aggregation across contacts, and detection depended on the number of contacts per gene. Allelic expression was quantified almost exclusively for protein-coding genes, so imprinted non-coding RNAs could be compared only with published estimates, and the imprinted gene reference comes from a dissection of the arcuate region. Trait assignments rest on field and genetic studies that, for the owl monkey and titi monkey, come from related species, and these traits vary within species. The analyses use two inbred strains and bulk tissue at 10-kb resolution. Cell-type-resolved and higher-resolution allelic maps, maps from placenta and developing brain, and direct measurement of imprinted expression in pair-bonding species such as the prairie vole would each provide a more direct test of whether mating system has shaped the regulation of imprinted genes. The allele-resolved contact maps, gene-level statistics and gene classifications reported here provide a resource for those studies.

## Methods

### Mice and tissue

All procedures were approved by the Institutional Animal Care and Use Committee of the University of Utah. C57BL/6J (B6; stock 000664) and CAST/EiJ (Cast; stock 000928) mice from The Jackson Laboratory were crossed reciprocally to produce F1bc (B6 mother × Cast father) and F1cb (Cast mother × B6 father) offspring. Mice were bred and housed as described previously [34], on ventilated racks under a 12-h light and 12-h dark cycle (lights on at 06:00) at 20–25 °C, with water and food (Teklad 2920X) available *ad libitum*. Pups were weaned at postnatal day 21 and housed in groups of up to five with same-sex littermates or mice of similar age. Hypothalami were dissected from adult female F1 mice at 8–10 weeks of age after isoflurane anaesthesia and decapitation, and were flash-frozen. PLAC-seq and RNA-seq were performed on hypothalamus samples from the same cohort. By sample identifier, eight of the nine PLAC-seq samples (all except BC15) are among the 14 RNA-seq samples.

### H3K27ac PLAC-seq

PLAC-seq [15] was performed on flash-frozen hypothalamus with a recombinant antibody against H3K27ac (AbFlex, Active Motif, catalogue number 91193) and the Arima Hi-C+ kit (Arima Genomics). Sequencing libraries were prepared by the University of Utah High-Throughput Genomics core facility and sequenced on an Illumina NovaSeq 6000 (S1 Reagent Kit v1.5, 2 × 150 bp) to 300–400 million read pairs per library. The same libraries were used to build the hypothalamus promoter contact map in our earlier study [34]. Nine libraries were used for the allele-resolved maps, five from F1bc mice (BC1, BC6, BC7, BC10 and BC15) and four from F1cb mice (CB1, CB3, CB4 and CB6). Quality metrics for these libraries, for one further F1cb library that was not included (CB14) and for one reverse-crosslinked negative-control library per cross are shown in Fig. S1.

### Allele-specific read assignment

Read pairs were assigned to parental alleles before contacts were called. Adapters were trimmed with Trimmomatic [36], and read pairs were aligned end to end with Bowtie 2 [37] (--sensitive) to a GRCm38 reference in which the positions of CAST/EiJ single-nucleotide polymorphisms [38] were masked with N. Alignments were split by allele with SNPsplit v0.3.2 [39] in paired-end mode. A read pair was assigned to the B6 or Cast allele when at least one of its reads carried an informative polymorphism and neither read carried the other allele. Pairs without an informative polymorphism and pairs with conflicting alleles were set aside. The B6 and Cast read pairs were converted back to FASTQ format with BEDTools [40] and processed separately.

### Allele-specific contact calling and annotation

Allele-assigned read pairs from the libraries of each cross were combined, which gave four sets of reads (F1bc B6, F1bc Cast, F1cb B6 and F1cb Cast). Significant contacts between 10-kb bins were called for each set with MAPS [41]. In this pipeline, read ends were aligned to mm10 with BWA-MEM [42], alignments with mapping quality below 30 and duplicate pairs were removed, and intrachromosomal pairs separated by more than 1 kb were kept as long-range pairs. Contacts were modelled for bin pairs up to 1 Mb apart with the zero-truncated Poisson regression model, with H3K27ac ChIP-seq peaks as anchors. The anchor peaks were called with MACS2 [43] (q < 0.05) from H3K27ac ChIP-seq of F1 hybrid hypothalamus (GEO GSE294476). All bin pairs with at least five allele-specific reads were retained with their read counts, expected counts and false discovery rates. A contact was considered significant in a map if it had at least 12 reads, an observed/expected ratio of at least 2 and FDR < 0.1. Bin pairs were assigned to genes with BEDTools pairtobed [40] when either bin overlapped a 2-kb window at an annotated transcription start site (Ensembl transcripts). The bin that contains the promoter is referred to as the promoter bin and the other as the distal bin. Analyses were restricted to autosomes and to pairs in which the promoter and distal bins differ. The contact set used throughout is the union of contacts that are significant in at least one of the four maps (241,604 bin pairs; 416,228 contact–gene pairs).

### Allelic contact indices

For each contact in the union set, allele-specific read counts were taken from each of the four maps; bin pairs not reported in a map (fewer than five reads) were assigned zero. Counts were scaled so that the four maps had equal total reads over the union set. For each cross we computed log_2_(B6/Cast) after adding a pseudocount of 1 (contact level) or, after summing reads over all contacts of a gene, a pseudocount of 5 (gene level). Because B6 is the maternal allele in F1bc and the paternal allele in F1cb, the strain index was defined as the mean of the F1bc and F1cb log_2_ ratios, and the parent-of-origin index as half of the F1bc ratio minus the F1cb ratio, which equals log_2_(maternal/paternal). Gene-level analyses used genes with at least 100 normalised allele-specific reads in each cross. To test whether a gene has a strain or parent-of-origin bias in its contacts, we applied a two-sided Wilcoxon signed-rank test to the contact-level indices of genes with at least five contacts and controlled the false discovery rate with the Benjamini–Hochberg procedure [44]. As a complementary test, we applied Fisher’s exact test to the 2 × 2 table of the number of significant contacts by allele and cross (Table S2).

### Allele-specific expression

RNA-seq was performed on hypothalamus samples from seven F1bc and seven F1cb adult female mice of the same cohort. Read pairs were aligned with HISAT2 [45] to the N-masked GRCm38 reference that was used for PLAC-seq, and aligned pairs were split by allele with SNPsplit v0.3.2 [39] in paired-end mode, using the same CAST/EiJ polymorphisms. Reads were counted per gene for each allele. The count table consists almost entirely of protein-coding genes; 18,046 genes were tested in F1bc and 18,082 in F1cb. Library sizes and TMM normalization factors were computed from the summed counts of the two alleles of each sample and applied to both alleles. Allelic expression was tested with edgeR quasi-likelihood F-tests [46,47]. Strain effects were tested separately in each cross with a design containing sample and allele terms, and estimates are expressed as log_2_(B6/Cast). The expression strain effect and parent-of-origin effect were derived from the two crosses in the same way as the contact indices. Genes with FDR < 0.05 in both crosses and the same direction of allelic bias were classed as strain-DE. Parent-of-origin expression was also tested in a model fitted to all 14 samples, with sample, allele and parent-of-origin terms. Its estimates were nearly identical to half the difference between the crosses (Pearson *r* > 0.999), and its *P* values and false discovery rates are reported in Table S2.

#### Combined contact and expression test

For the 11,612 genes with both a gene-level parent-of-origin contact test and an allelic expression test, we combined the two P values with a signed Stouffer method. Each two-sided P value was converted to a z score, z = Φ⁻¹(1 − P/2). Each z score was signed by the direction of its own estimate: the parent-of-origin contact index for contacts, and log₂(maternal/paternal) from the joint edgeR model for expression. The combined score, (z_contact + z_expression)/√2, was converted back to a two-sided P value, and P values were corrected across genes with the Benjamini–Hochberg method. Agreeing directions strengthen the combined score and opposing directions cancel. Among genes not on any imprinted gene list, 4.95% had a combined P < 0.05, close to the 5% expected under the null. The test therefore asks whether the two data types together reveal parent-of-origin effects that neither detects alone.

#### Strain groups and SNP density

Genes with significant strain bias in expression in both crosses (strain-DE) were classified using the gene-level strain contact test. Contact-associated genes also had significant strain bias in contacts (FDR < 0.05), and were called concordant when the contact strain index and the mean expression log₂(B6/Cast) had the same sign. Contact-independent genes had 30 or more contacts, contact FDR > 0.5 and an absolute strain index below 0.1 (Table S11). CAST/EiJ SNPs from the SNPsplit reference [38] were counted in each 10-kb bin (20.0 million autosomal SNPs). At the contact level, we kept autosomal contacts with at least 10 allele-assigned reads in each cross (385,312 contacts). We called a contact strain-biased when |log₂(B6/Cast)| ≥ 1 in both crosses with the same sign, and parent-biased when the signs were opposite. Each outcome was modelled by logistic regression on log₂(SNPs + 1) in the distal bin and in the promoter bin, adjusting for log read depth, entered both as a linear term and as deciles. Within concordant genes, SNP counts in distal bins biased toward the gene’s expressed strain were compared with the gene’s other distal bins, by Wilcoxon signed-rank test on per-gene means and by logistic regression adjusting for depth. Promoter-bin SNP counts in concordant versus contact-independent genes were compared by logistic regression adjusting for total contact depth and mean expression (logCPM). A gene with more than one promoter bin was given its first promoter bin; using its most SNP-rich bin gave the same ordering. Parent-biased contacts served as a control, because parent-of-origin bias should not depend on sequence differences between the strains.

### Imprinted genes

The reference set comprised genes with significant parent-of-origin expression at a 1% false discovery rate in the hypothalamic arcuate region in Bonthuis et al. [8]. That study called the sample arcuate nucleus (ARN), but the dissection was not confined to the nucleus, so we refer to it as the arcuate region. Allele-silenced imprinted genes are those with at least 99% of expression from one parental allele in at least one tissue (canonical in [8]), and all others are allele-biased (non-canonical in [8]). Genes were matched to the contact tables by Ensembl gene identifier and, where identifiers had changed, by gene symbol. For annotation of the genome-wide scan and as a sensitivity analysis, we also used genes imprinted in any tissue in that study and a curated list of mouse imprinted genes compiled from geneimprint.com and Perez et al. [5].

### Parent-of-origin imbalance at H3K27ac peaks

For this analysis, PLAC-seq reads were aligned to mm10 with BWA-MEM [42], reference mapping bias was controlled with WASP [48], duplicates were removed, and read pairs with mapping quality of at least 20 were assigned to an allele when all informative polymorphisms agreed. Allele-specific reads were counted at H3K27ac ChIP-seq peaks with BEDTools multicov [40] in nine libraries, four from F1bc mice (BC1, BC6, BC7 and BC8) and five from F1cb mice (CB1, CB3, CB4, CB6 and CB9); BC8 and CB9 were not among the libraries used for the allele-resolved contact maps. Counts were modelled with DESeq2 [49] with terms for allele (B6 or Cast) and parent of origin (maternal or paternal). The allele term absorbs strain effects and reference bias, and the parent-of-origin term captures imbalance that reverses between crosses. Fold changes were shrunk with apeglm [50]. Autosomal peaks with adjusted *P* < 0.05 and an absolute log_2_ fold change above 0.5 were considered imbalanced.

### Accelerated regions

Conserved and accelerated regions were identified as in our earlier work [33,34], from the 447-way mammalian Cactus alignment distributed by the UCSC Genome Browser, which combines the Zoonomia mammals with additional primate genomes [51–53], with the mouse as reference. For each analysis, 10 background species without the trait were chosen to span mammalian orders and to include a close relative of each foreground species, and foreground lineages with independent origins of the trait were paired with matched control lineages that lack it (Fig. 5A; Table S7). Species-subset alignments were extracted with hal2maf [54] and filtered with MafFilter [55], and polytomies in the tree were resolved with ape [56]. A neutral model was fitted with phyloFit in rphast [57] on non-coding alignment from five autosomes. Conserved regions were called on the background species with phastCons [58] (expected length 45 bp, target coverage 0.3, rho 0.31) and retained if they were at least 10 bp long and aligned in at least two foreground species. Each region was tested for acceleration on each foreground branch with the phyloP likelihood ratio test [59], and q values were computed for each species [60]. Regions with q < 0.05 in two or more foreground lineages were designated pARs. The expected number of regions accelerated in at least *k* lineages under independence was computed from the per-lineage rates.

#### Region coordinates are in mm10

The exon annotation used when the regions were generated (GENCODE M35 [61]) was in GRCm39 coordinates, so the exclusion of coding exons was incomplete: 16.7–17.3% of conserved regions and 6.8–8.0% of pARs overlapped mm10 coding sequence. All regions that overlap coding sequence (UCSC knownGene) were removed before the enrichment analyses.

#### Lineage tiers

Before testing, each lineage was scored from published field and genetic studies for genetic monogamy, direct male care and pair-bond behaviour (Table S7b). Kinship-primary lineages had genetic evidence of low extra-pair paternity or strong direct male care; pair-bond-primary lineages had experimental partner preference or lasting pair bonds in the field. Controls were paired by order and family (owl monkey with tufted capuchin, titi monkey with mantled howler, gibbon with orangutan, marmoset with spider monkey, wolf with domestic cat, prairie vole with brown rat, beaver with ground squirrel). For each lineage, accelerated regions (q < 0.05) among the autosomal non-coding conserved regions of its own analysis were tested for overlap with imprinted-gene contact regions (Fisher’s exact test, with logistic regression adjusting for width and GC content). Lineages within a set were pooled with the Mantel-Haenszel estimator, trait and control pooled odds ratios were compared on the log scale, and specificity was assessed against 2,000 random gene sets matched by decile of conserved regions in their contact regions. Convergence was tested within each primary set; because the kinship-primary lineages come from two analyses with different background species, their convergence was tested on the 369,985 conserved regions shared exactly by both analyses.

### Enrichment tests

Features were defined in mm10 from the union contact set: the promoter and distal bins of contacts of a gene set, merged into non-overlapping intervals. For each lineage set, autosomal non-coding CRs were classed as pARs or other CRs and by whether they overlap a feature, and the resulting 2 × 2 table was tested with Fisher’s exact test, as in LOLA [62]. Odds ratios adjusted for covariates were obtained by logistic regression of pAR status on feature overlap, log width, GC content and its square. Trait and matched control odds ratios were compared with the Woolf test of homogeneity [63]. Specificity was assessed in three ways: by repeating the test among CRs that lie in the contact region of any gene; by comparing the imprinted-gene odds ratio with those of 2,000 random gene sets of the same size, matched to the imprinted genes by decile of the number of CRs in their contact regions; and by a permutation test in which pAR labels were rotated along the ordered CRs of each chromosome (10,000 rotations), which preserves the clustering of pARs and of the feature. For individual genes, the number of pARs in the gene’s contact region was compared with the binomial expectation from its number of CRs.

### Statistics and software

Analyses were performed in R 4.5.3 with data.table, GenomicRanges, DESeq2, edgeR and ggplot2. Combined tests and SNP-density models were run in Python 3 with SciPy and statsmodels. Correlations are Spearman rank correlations. Confidence intervals for proportions are exact binomial intervals, and tests are two-sided unless stated. Multiple testing was controlled with the Benjamini–Hochberg procedure [44].

## Data and code availability

PLAC-seq data from F1 hybrid hypothalamus are available from the Gene Expression Omnibus (GEO) under accession GSE295850, and the H3K27ac ChIP-seq data used for anchor peaks under GSE294476. Allele-specific RNA-seq reads will be deposited in GEO before publication. Analysis scripts for the results reported here are in scripts/biorxiv_manuscript of the project repository (public location to be added). Supplementary Tables S1–S11 contain the gene-level, peak-level and region-level results.

## Acknowledgements

National Institutes on Aging R01AG064013 (C.G.); National Institutes of Mental Health R01MH109577 (C.G.); National Institutes on Aging RF1AG077201 (C.G.).

## Author contributions

Conceptualization: E.F., C.G.; Methodology: E.F., R.S., S.S., D.T., C.G.; Investigation: E.F., R.S., S.S., D.T.; Visualization: E.F., R.S., C.G.; Funding acquisition: C.G.; Project administration: C.G.; Supervision: C.G.; Writing – original draft: E.F., R.S., C.G.; Writing – review & editing: E.F., R.S., S.S., C.G.

