## Supplementary materials for "Allele-resolved maps of imprinted gene regulation in the hypothalamus test the kinship theory across mammals"


This file contains Supplementary Figures S1–S3 and the legends for Supplementary Tables S1–S11, which are provided as a separate workbook (Supplementary_Tables_S1-S11_v5.xlsx).

**A**

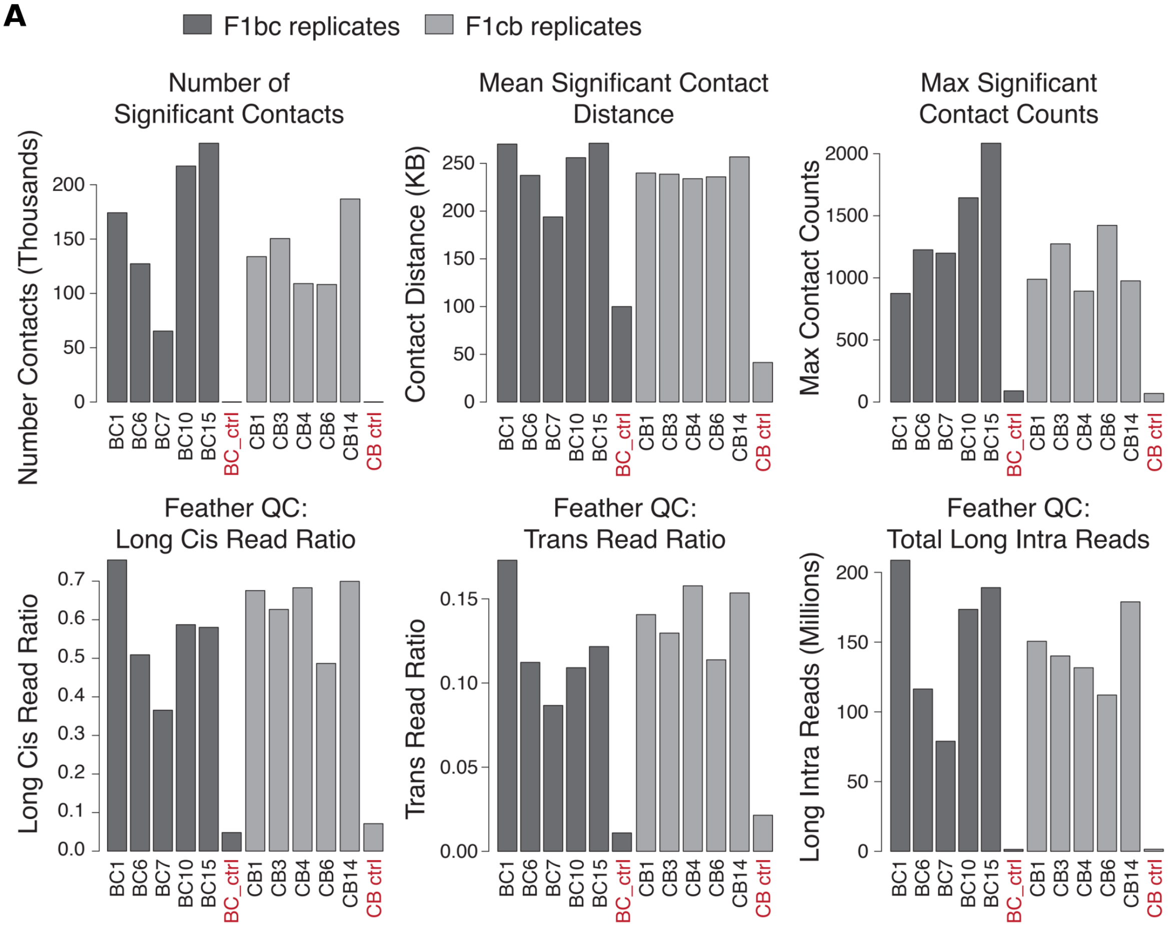


**B** Contacts significant in only one of the four allele maps

| Cross | Allele | Parent | Significant contacts | Significant only in this map | Share of the map's calls |
| --- | --- | --- | ---: | ---: | ---: |
| F1bc | B6 | maternal | 145,875 | 30,159 | 20.7% |
| F1bc | Cast | paternal | 134,945 | 24,099 | 17.9% |
| F1cb | B6 | paternal | 134,014 | 24,328 | 18.2% |
| F1cb | Cast | maternal | 124,322 | 20,038 | 16.1% |
| Mean ± SD (4 maps) | | | 134,789 ± 8,814 | 24,656 ± 4,164 | 18.2 ± 1.9% |

**Figure S1. PLAC-seq library quality and contacts unique to each allele map. (A)** Number of significant contacts, mean distance of significant contacts and maximum read count of a significant contact (top), and the fraction of long-range *cis* read pairs, the fraction of *trans* read pairs and the number of long-range intrachromosomal read pairs (bottom) for five F1bc and five F1cb libraries. All except CB14 were used for the allele-resolved maps. Reverse-crosslinked negative-control libraries are labelled in red. Read-pair metrics are from the quality-control output of the MAPS pre-processing step (feather) [1]. **(B)** For each of the four allele maps, the number of significant contacts (at least 12 allele-specific reads, observed/expected of at least 2 and FDR < 0.1), the number significant in that map and in none of the other three, and that number as a share of the map’s significant contacts. Mean ± SD is across the four maps.

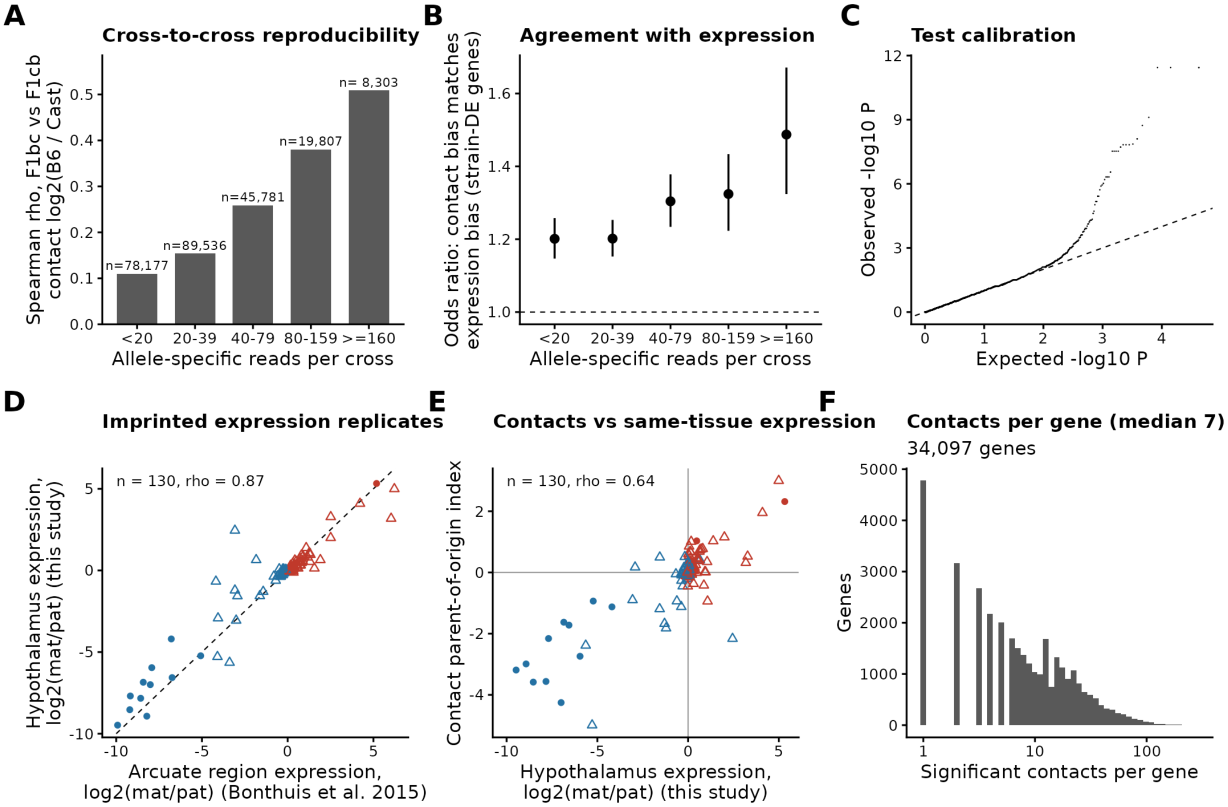


**Figure S2. Noise in contact-level allelic ratios, test calibration and validation of imprinted expression.** (**A**) Spearman correlation between F1bc and F1cb of contact-level $\log_2$(B6/Cast) read ratios, by the number of allele-specific reads per cross (the lower of the two crosses). (**B**) Odds ratio for agreement between the direction of contact bias and the direction of expression bias for contacts of strain-DE genes, by read depth (bars, 95% confidence intervals). (**C**) Quantile–quantile plot of signed-rank test *P* values for parent-of-origin contact bias among genes not known to be imprinted. Departure in the upper tail reflects unannotated genes in imprinted domains. (**D**) Parent-of-origin expression in hypothalamus (this study) against arcuate region estimates [2] for imprinted genes. Dashed line, identity. (**E**) Contact parent-of-origin index against parent-of-origin expression from this study. (**F**) Number of significant contacts per gene. Colours and symbols in D and E as in Fig. 2A.

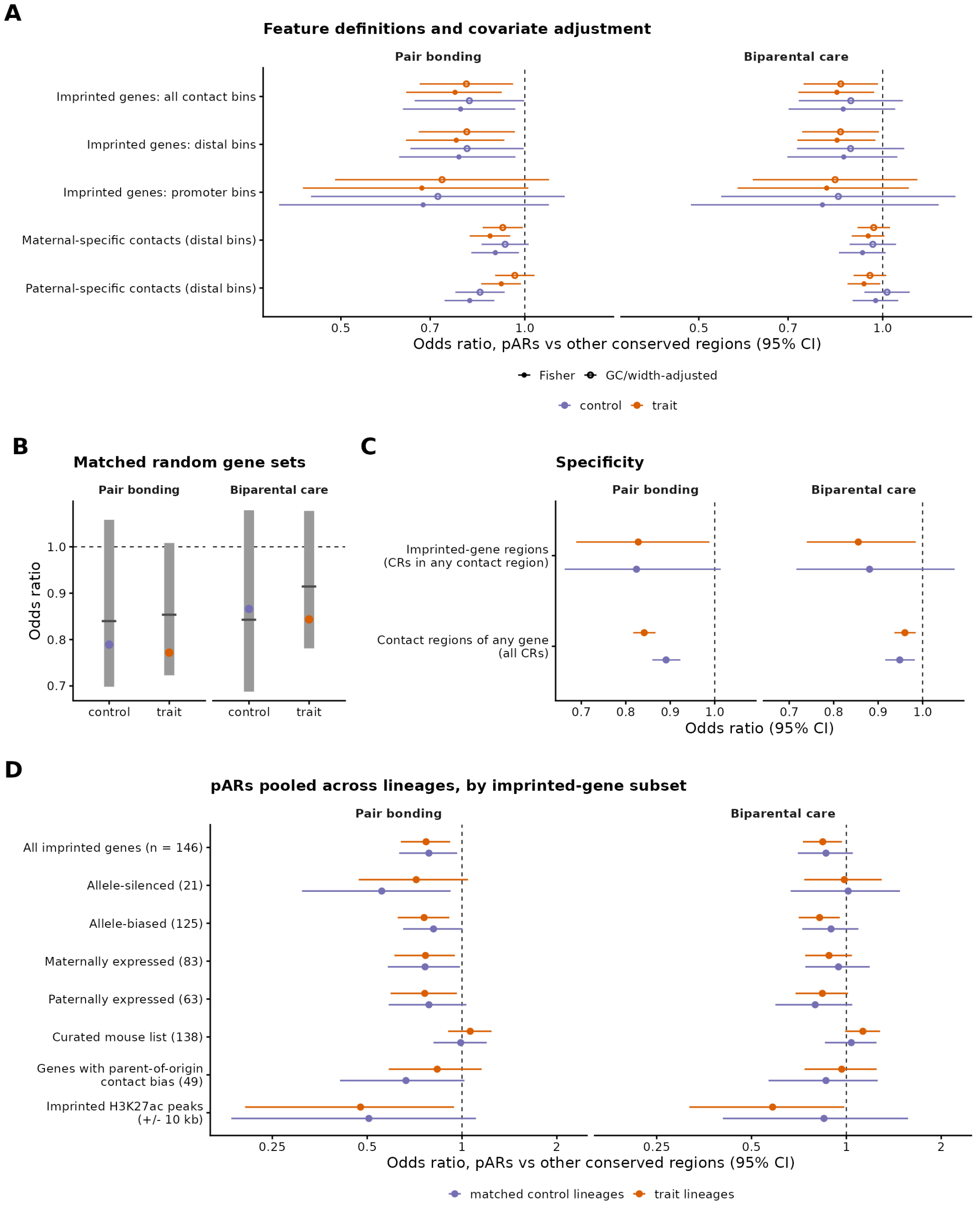


**Figure S3. Sensitivity analyses for pAR enrichment.** (**A**) Odds ratios for pARs relative to other conserved regions in the promoter bins, distal bins or all contact bins of imprinted genes, and in the distal bins of contacts that were significant only on the maternal allele or only on the paternal allele in both crosses. Filled symbols, Fisher’s exact test; open symbols, logistic regression adjusted for region width and GC content (bars, 95% confidence intervals). (**B**) Odds ratios for imprinted genes (coloured points) compared with 2,000 random gene sets matched for the number of conserved regions in their contact regions (grey bars, central 95% of the null distribution; black marks, median). (**C**) Odds ratios for pARs in the contact regions of any gene among all conserved regions, and in imprinted-gene regions among conserved regions that lie in the contact region of any gene. Trait lineage sets, orange; matched control lineage sets, purple. **(D)** Odds ratios (Fisher’s exact test; bars, 95% confidence intervals) for overlap of pARs, pooled across the lineages of each analysis, relative to other tested non-coding conserved regions, with the promoter and distal bins of contacts of subsets of arcuate-region imprinted genes: all entries, allele-silenced and allele-biased genes, maternally and paternally expressed genes, a broader curated list of mouse imprinted genes, genes with significant parent-of-origin contact bias, and H3K27ac peaks with parent-of-origin imbalance (±10 kb). Numbers of gene entries are in parentheses. Trait lineage sets, orange; matched control lineage sets, purple (Table S8).

### Supplementary Tables

**Table S1.** Allele-resolved H3K27ac PLAC-seq contact maps: significant promoter-anchored contacts for each allele and cross, and sharing of contacts among the four maps.

**Table S2.** Gene-level allelic contact and allelic expression for every gene with at least one significant contact, including strain and parent-of-origin indices, signed-rank tests across contacts, Fisher’s exact test on counts of significant contacts, allele-specific RNA-seq estimates for each cross and the joint parent-of-origin expression model.

**Table S3.** Agreement between strain-biased contacts and strain-biased expression at the gene level and the contact level, reproducibility of allelic ratios between reciprocal crosses, and a summary of the allele-specific RNA-seq.

**Table S4.** Imprinted genes: parent-of-origin contact index, tests, expression and agreement by imprinting class (allele-silenced or allele-biased; maternally or paternally expressed).

**Table S5.** Genes with significant parent-of-origin contact bias in the genome-wide scan (signed-rank FDR $< 0.05$ and at least a twofold bias). Nearest imprinted gene and distance use mm10 positions.

**Table S6.** H3K27ac peaks with parent-of-origin imbalance of PLAC-seq reads (DESeq2, adjusted $P < 0.05$ and $|\log_2 \text{ fold change}| > 0.5$), with the nearest imprinted gene by mm10 position.

**Table S7.** Species used in the pair-bonding and biparental-care analyses with their roles, taxonomy, mating or parental-care system and the rationale for their selection; accelerated regions per lineage; and observed versus expected convergence.

**Table S7b.** Lineages ranked by hypothesis: evidence for genetic monogamy, direct male care and pair bonding in each trait and control lineage, each trait lineage’s tier (primary or secondary) for the kinship and pair-bonding hypotheses and its matched control lineage, and the supporting references.

**Table S7c.** Accelerated regions ($q < 0.05$) in the promoter and distal bins of contacts of arcuate-region imprinted genes, for each trait lineage and its matched control: counts, percentages, Fisher’s exact odds ratios with 95% confidence intervals and P values, and odds ratios adjusted for region width and GC content.

**Table S7d.** Mantel–Haenszel pooled odds ratios for the primary and secondary lineages of each hypothesis, with heterogeneity tests, the pooled odds ratios of the matched control lineages, and the ratio of trait to control odds ratios with its P value.

**Table S7e.** Pooled odds ratios with each primary lineage left out in turn, with the corresponding trait-versus-control P values.

**Table S7f.** Conserved regions accelerated in two or more primary lineages of each hypothesis: their number, the number in imprinted-gene contact regions, and odds ratios for trait and matched control lineages.

**Table S7g.** Comparison with 2,000 random gene sets matched for the number of conserved regions in their contact regions: observed pooled odds ratio and trait/control ratio, median random odds ratio and empirical P values.

**Table S8.** Enrichment tests for pARs in non-coding regions that contact imprinted genes: region sets, features, Fisher and adjusted tests, Woolf tests, specificity and permutation tests.

**Table S9.** pARs located in imprinted-gene contact regions and observed and expected pAR counts for each imprinted gene.

**Table S10a.** Genes with significant parent-of-origin expression in this study (joint-model FDR $< 0.05$) that are not in the arcuate-region imprinted gene set, with their contact parent-of-origin index and test, whether they are on a curated list of mouse imprinted genes, and the nearest known imprinted gene.

**Table S10b.** Genes significant (FDR $< 0.05$) in a combined test of parent-of-origin bias in contacts and expression (signed Stouffer combination of the two P values; 11,612 genes tested), with each test’s estimate and P value, the test or tests that detected the gene, and whether it is on an imprinted-gene list.

**Table S11.** Strain-DE genes classified by contact behaviour: contact-associated genes, concordant or discordant (significant strain bias in contacts in the same or opposite direction as expression), and contact-independent genes (30 or more contacts and no allelic difference), with contact and expression estimates and the coordinates of strain-biased distal bins.
